# Generating high-confidence isoform-level transcriptomes for 20 human tissues

**DOI:** 10.64898/2026.12.21.775895

**Authors:** Honey E. Mekonen, Tanvi Herwadkar, Amanda O. Li, Joshua Mayol, Russel Corbett-Detig, Alessandro Calicchio, Michael J. Borja, Mark Diekhans, Christopher Vollmers

## Abstract

The vast majority of human genes produce multiple transcript isoforms through alternative splicing as well as transcription start site and polyA site usage. These isoforms display distinct expression patterns and can encode protein variants with specialized tissue-specific functions. Although major progress in gene-level and isoform-level annotation has been made in the past two decades, there is still a lack of resources that provide comprehensive tissue-specific isoform annotations for humans.

Here, we generate a Tissue-Specific Atlas of Human Isoforms (TAHI) across 20 human tissues by combining PacBio Kinnex and ONT R2C2 long read sequencing approaches. We compiled the resulting data with the IG-28 tool to identify and quantify the most comprehensive list of high-confidence full-length human isoforms to date. By freely providing raw data and isoform annotations, TAHI provides a powerful resource for investigating the specialized functions of isoforms within and across tissues. Tissue-specific TAHI isoform annotations will allow scientists to improve the design of experiments as well as the analysis of their results.

## INTRODUCTION

The vast majority of genes in the human genome express more than one transcript isoform^1^. GENCODE annotates roughly 20,000 protein-coding genes with 278,455 protein-coding transcript isoforms, which encode 172,117 distinct proteins^2^, often with distinct functions^3^. Genes can express different isoforms at different levels in different tissues^4–6^, resulting in distinct isoform compositions across human tissues. These distinct isoform compositions in turn underlie tissue-specific functions^6^, and their dysregulation has been linked to many diseases, including cancers, neurodegenerative disorders, and autoimmune diseases^7^. Comprehensive, tissue-specific isoform annotations are therefore essential to understand how different tissues perform shared and distinct functions in health and disease. Over the years, foundational resources have been created to capture isoform diversity. GENCODE^2^ performs automated and manual gene and transcriptome annotation to provide human reference gene and transcript annotations, which in turn serve as the backbone of most transcriptome analyses (e.g. short-read RNA-seq read alignments). While GENCODE captures isoform diversity – it contains over 600,000 transcript isoforms originating from close to 80,000 genes – it does not contain information on which tissues express which isoforms at what levels.

Because transcript fragments produced by short-read RNA-seq are difficult to reassemble into accurate, complete isoforms, this gap remained until the advent of powerful long-read sequencing technology. Projects have since used long-read sequencing platforms, including Oxford Nanopore Technologies (ONT)^8^ and Pacific Biosciences (PacBio)^9^, to generate isoform-level transcriptomes. ENCODE^10^ performed long-read full-length cDNA sequencing on several human tissues using the PacBio Iso-Seq method. However, most tissues were analyzed at a depth of around 1 million reads, which is too low to comprehensively characterize human bulk transcriptomes. The Genotype-Tissue Expression (GTEx) project^11^ also created full-length cDNA sequencing data for multiple human tissues^6^. While GTEx achieved much higher read numbers than ENCODE, it relied on Oxford Nanopore Technologies PCR-cDNA protocols, which generated inaccurate reads with a median length of about 700nt – far shorter than the human transcriptome – thereby falling short of capturing representative human transcriptomes. As a result, no comprehensive, openly accessible resource of full-length, tissue-specific isoforms across human tissues currently exists.

While both ENCODE and GTEx are hampered by shortcomings of PacBio and ONT at the time their data were produced – read throughput and accuracy/lengths, respectively – there are now methods that address these shortcomings: Kinnex^12^ and R2C2^13^. Kinnex can increase the read output of PacBio sequencers by 8-fold on bulk full-length cDNA sequencing. R2C2 eliminates about 80% of sequencing errors from ONT reads and generates much longer full-length sequences than the PCR-cDNA workflow^14^. Further, R2C2 allows for stringent cDNA size selection and sequencing^15^.

Analyzing datasets produced by these high-throughput methods comes with its challenges, as many tools were designed and tested on much smaller datasets. To address this, we have recently released the IG-28 tool, which enables the identification and quantification of high-confidence isoforms from a mix of Kinnex and R2C2 data^15^. By defining complete full-length isoforms, including 5′ and 3′ UTRs, splice junctions, and poly(A) sites, IG-28 can accurately capture complex, spliced transcriptomes, and more generally reveal new levels of functional variation within human transcriptomes.

Here, we generated a full-length cDNA dataset from commercially available RNA from 20 human tissues using PacBio Kinnex and the ONT-based R2C2 method. To complement the shorter full-length cDNA reads (1–2 kb) generated by PacBio Kinnex (PacBio), we used ONT-based R2C2 and SageELF-based size-selection to generate longer fl-cDNA reads. Analyzing the combined ∼450 million fl-cDNA dataset yielded tissue-specific isoform-level transcriptome annotations for the 20 analyzed tissues. We show that the number, quality, and length of the fl-cDNA reads as well as the analysis by the IG-28 tool makes TAHI the most comprehensive resource of human transcriptome annotations to date.

## RESULTS

### Read level quantification

To construct a comprehensive tissue-level transcriptome dataset for 20 human tissues (Table S1), we purchased RNA samples from commercial suppliers. Each RNA sample originated from the tissue of a single individual.

We used two separate sequencing approaches to generate a full-length cDNA dataset that both contained a large number of reads and covered a large range of transcript lengths. The first sequencing approach we used was PacBio Kinnex. For this approach, RNA samples were converted into fl-cDNA using the standard PacBio Kinnex workflow. fl-cDNA molecules were then concatenated and sequenced on the PacBio Revio. The resulting HiFi reads were deconcatenated and demultiplexed. Overall, the PacBio Kinnex approach resulted in a total of ∼400 million fl-cDNA reads – about 20 million reads per tissue – that had a median length of 1.5kb and a 90th percentile length of 2.5kb in the majority of the tissues (Fig. 2).

**Fig. 1:**
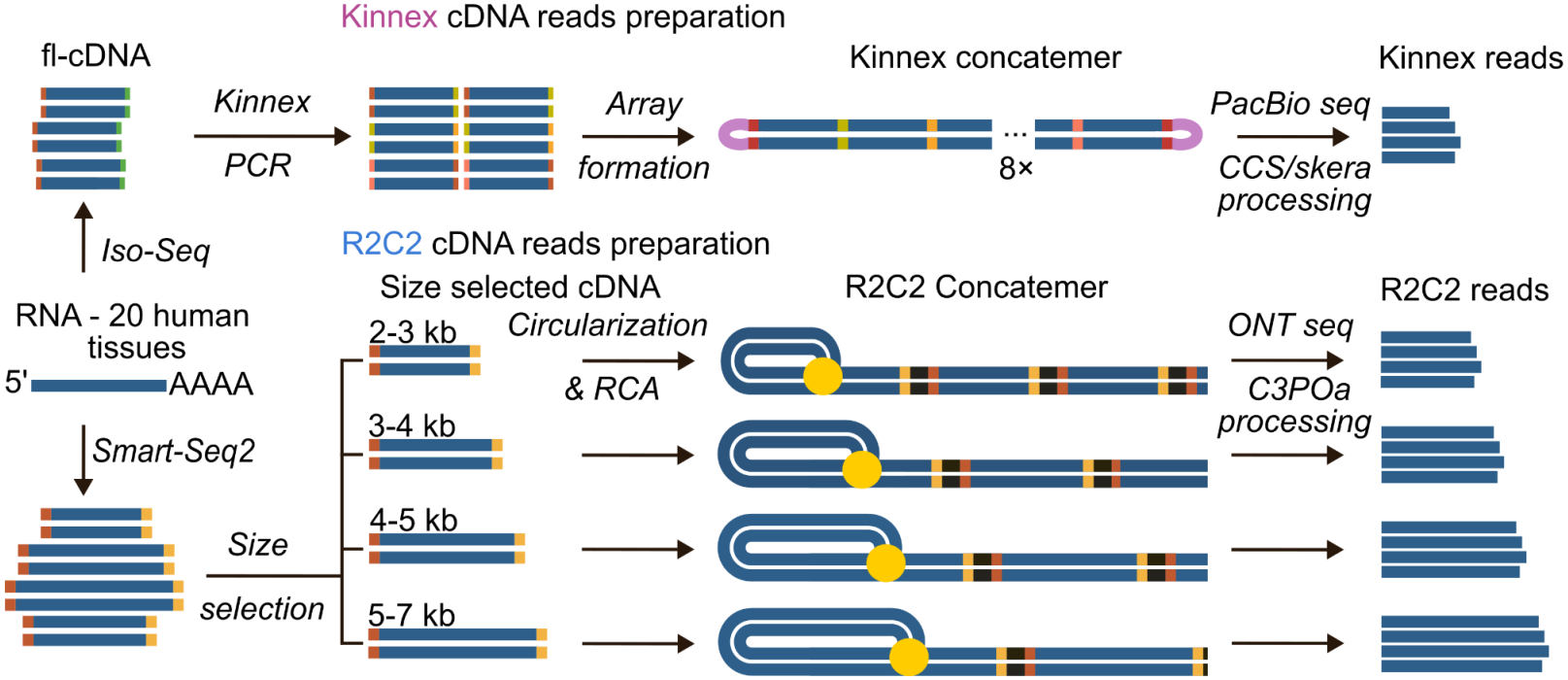
TAHI workflow. TAHI combines the Kinnex-PacBio and R2C2-ONT approaches to generate full-length bulk RNA-seq data for humans. The Kinnex approach uses the Iso-Seq protocol to generate short fl-cDNA, then uses the Kinnex protocol to concatenate fl-cDNA into a large dsDNA, which is circularized and sequenced to generate HiFi reads at high throughput. In the R2C2 approach, the Smart-seq2 protocol was used to generate fl-cDNA. SageELF fractionates cDNA by size into different bins. The R2C2 protocol is used to process each bin separately, producing relative read counts across all bins after sequencing.

**Fig. 2:**
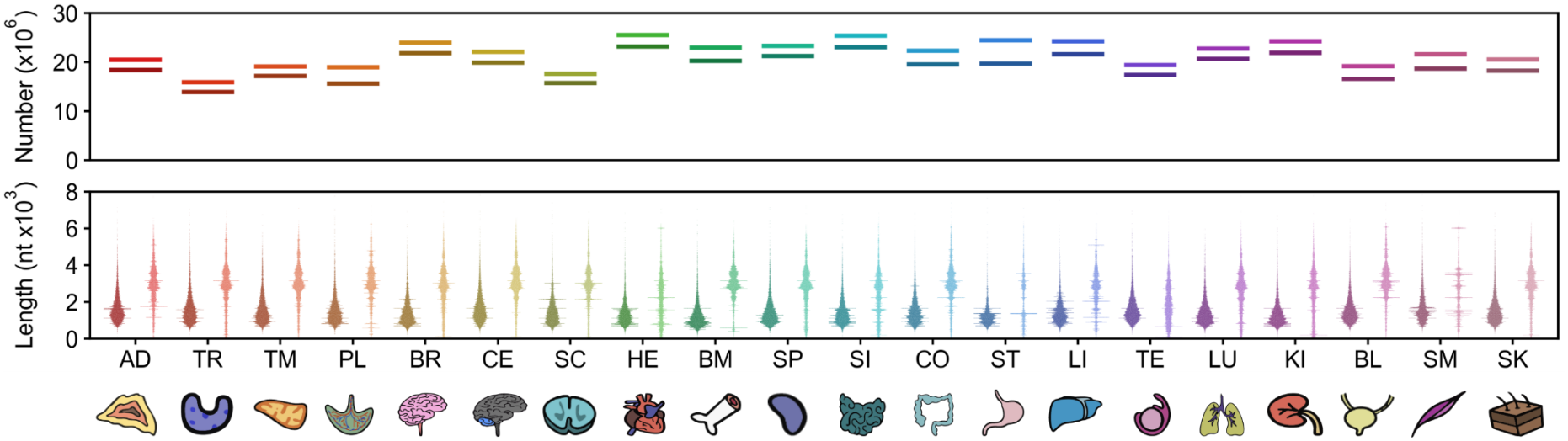
Kinnex and R2C2 read characteristics. *(Top)* Read counts in millions of Kinnex only (*dark bar*) and combined (Kinnex+R2C2) reads. *(Bottom)* Insert length comparison between Kinnex and R2C2 reads. The left (*darker*) swarmplot shows Kinnex read length and the right (*lighter*) shows R2C2 read length distributions.

The second approach we used was the ONT-based R2C2. For this approach, we converted RNA into fl-cDNA using a modified Smart-seq2 protocol, which allowed us to use dual-unique indexing for each tissue as well as unique molecular identifiers (UMIs). We pooled the indexed fl-cDNA from all tissues and then used SageELF to fractionate it into separate size bins. We then independently processed four size bins (2-3 kb, 3-4 kb, 4-5 kb, and 5-7 kb) using the R2C2 method. The resulting R2C2 DNA was sequenced on the P48 using R10.4 flow cells, and the current data were basecalled with the dorado ‘sup’ model (r10.4.1_e8.2_400bps_sup@v5.0.0). These raw basecalls were then processed using C3POa (v3.2) to create accurate R2C2 consensus reads. C3POa also demultiplexed these reads into the separate tissues. For each tissue, reads with the same UMI were merged using BC1 (v0.95)^16^ and polyA trimmed using an IG-28 utility (remove_polyA.py). Reads from the different length bins were then combined for each tissue. Overall, the R2C2 approach resulted in a total of 50 million reads – about 2.5 million reads per tissue – that had a median length of 2.5kb and a 90th percentile of 4.1kb in the majority of the tissues (Fig. 2).

### Gene-level validation of the TAHI dataset

Before proceeding with a detailed isoform-level analysis of the completed fl-cDNA dataset, we first wanted to ensure that the RNA samples we purchased and processed were representative of the tissues they originated from. To this end, we compared gene expression from our dataset with publicly available bulk gene expression data from GTEx (v11), based on short-read RNA-seq of thousands of tissue samples. We generated gene expression data based on the TAHI dataset using IG-28. We used IG-28 module A to align the TAHI dataset to the human genome (GRCh38) with minimap2^17^. We then used IG-28 module G to run featureCounts ^18^ on the dataset and decomposed the results by tissue to generate a Tissue-by-Gene count matrix. Next, we normalized this count matrix (rpm) and compared it to the normalized bulk gene expression data from GTEx (V11) (tpm). There were 17 tissues in the TAHI dataset that matched tissues in the GTEx gene expression data – some exactly, others differing in the specific region of the analyzed tissue. Overall, all tissues except testis showed a high baseline correlation with all other tissues (Spearman’s ρ = 0.805–0.839), indicating that many tissues express many of the same genes at comparable levels (Fig. 3).

**Fig. 3:**
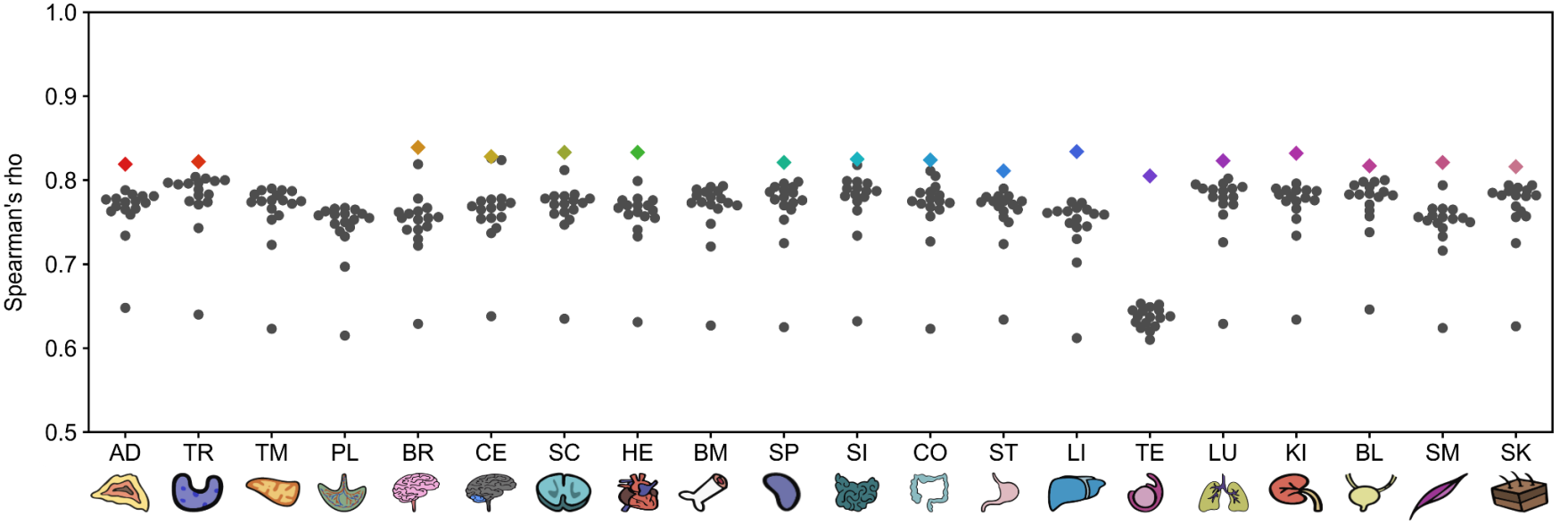
Gene expression correlation between tissues. Spearman correlation between gene expression values was determined by TAHI data and GTEx gene expression data for each tissue. If a close match between TAHI and GTEx tissues existed, the pairwise comparison of that match is highlighted with a diamond-shaped point in the same color as Fig. 2.

Without exception, all TAHI tissues showed the highest correlation with their closely matched GTEx counterparts. Moreover, groups of tissues with related functions also showed high correlation: neuronal tissues (brain, cerebellum, and spinal cord) (Spearman’s ρ = 0.828–0.839), and tissues of the GI tract (small intestine, colon, and stomach) (Spearman’s ρ = 0.811–0.825)(Fig. 3). TAHI testis showed very low correlation with all GTEx tissues except testis. This is consistent with testis’ unique transcriptional profile, which may reflect its unusually broad, germ-cell-driven transcriptome^19^ (Fig. 3).

### Identifying and characterizing isoforms in the TAHI dataset

Having validated that our commercial RNA samples were representative of their respective tissues, we proceeded to characterize isoforms within each tissue. To identify and quantify high-confidence transcript isoforms for each of the 20 human tissues, we used IG-28. IG-28 identified between ∼28,000 (skeletal muscle) and 67,000 (testis) isoforms with an average length of 2.7kb. Further, IG-28 generated isoform sets for each tissue but quantified each isoform separately for Kinnex and R2C2. This allowed us to investigate how the size-selected R2C2 data contributed to isoform identification. We found that isoforms 1–3 kb in length contained a majority of Kinnex reads. However, isoforms 3–6 kb in length contained a majority of R2C2 reads– despite R2C2 reads only making up about ∼12% of the TAHI dataset (Fig. 4A).

**Fig. 4:**
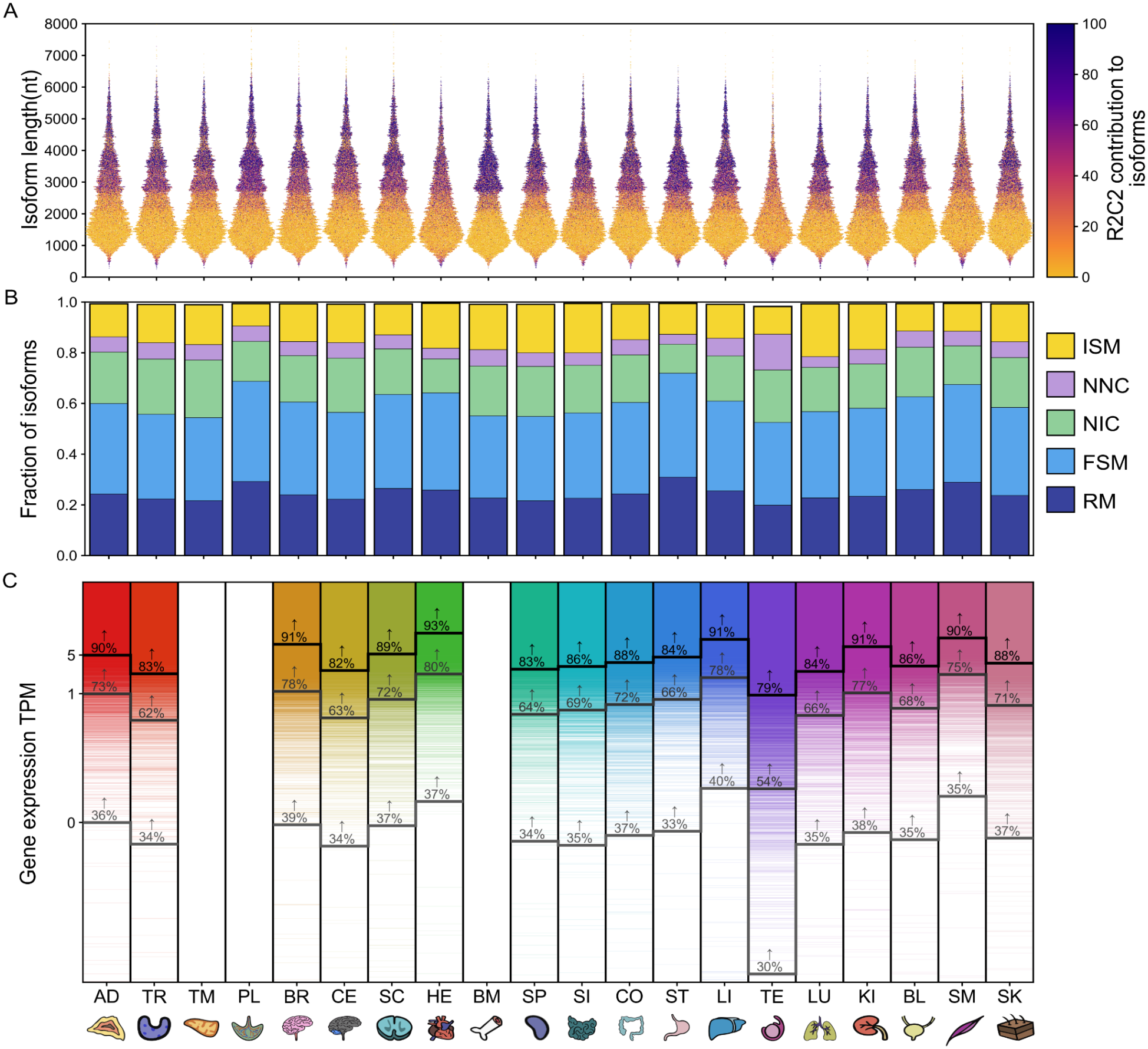
TAHI transcriptome characteristics. For each tissue: A) The lengths of the identified isoforms are shown as swarm plots. Kinnex isoform contribution is shown in yellow, and R2C2 contribution is shown in dark blue. B) The structural categories of multi-exon TAHI isoforms as determined by SQANTI3 are shown as stacked bars. C) Genes are rank-ordered based on their expression level in GTEx (v11) gene expression data. Genes are marked by a horizontal colored line if at least a single isoform is assigned to them in the respective tissue; 0, 1, and 5 TPM levels in gene expression data are indicated by horizontal black lines. The percentage of genes expressed higher than the indicated TPMs with at least one isoform assigned to them is shown adjacent to their respective lines.

Next, we used SQANTI3^20^ to classify our tissue-level isoform sets based on matches to reference transcript isoforms in GENCODEv49^21^. Based on the GENCODEv49 reference transcript isoforms, SQANTI3 classifies isoforms called by IG-28 into the following major categories: ‘full splice match’ (FSM, when the entire splice junction chain (SJC) of an identified isoform matches the SJC of a reference isoform), ‘novel in catalog’ (NIC, when an identified isoform contains only splice sites present in the reference annotation but those splice sites are combined into at least one splice junction that is not found in the reference annotation), ‘novel not in catalog’ (NNC, when an identified isoform contains at least one splice sites that is not present in the reference annotation), ‘incomplete splice match’ (ISM, when the SJC of an identified isoform is a partial match to the SJC of a reference isoform), intergenic (IG, isoforms found in intergenic regions), and Other (for all the transcripts that can’t be placed in one of the previous categories). We also used the FSM subcategory ‘reference match’ (RM), which represents FSM isoforms whose 5’ and 3’ ends closely match the reference isoform they are assigned to. This category is useful to identify TSS and polyA novelty within the FSM category.

By quantifying these categories across the isoform sets of all 20 tissues, we found that Intergenic isoforms made up a surprisingly large share. About 20% of isoforms were categorized as intergenic in every tissue, a category that was largely absent from our previous mouse study using a similar workflow^22^ (Fig. S1). Most of these intergenic isoforms were mono-exonic and, as such, were most likely artifacts of mispriming on trace amounts of DNA present in the commercially acquired RNA samples.

While we retained mono-exonic isoforms in the isoform sets we released as part of the TAHI dataset, we have excluded all mono-exonic isoforms from further analysis in this study. Although a detailed analysis of these isoforms was beyond the scope of this study, they may warrant future investigation.

After analyzing isoforms that contained at least one splice junction, we observed that RM isoforms made up ∼40% of all isoforms, meaning the TSS, splice junction chain (SJC), and polyA site all matched the reference. ∼20% of all isoforms were FSM (but not RM) isoforms with the same SJC as a reference transcript but a different TSS, polyA site, or both, indicating alternative transcript start and end sites (Fig. 4B). About 20% of isoforms were NIC, similar across tissues, and ∼5% were NNC, which contain at least one novel splice site. NNC proportions were consistent across tissues except testis, which had an elevated fraction of NNC isoforms. This is consistent with our gene-level analysis and overall isoform numbers, in which testis expressed the most genes and yielded the most isoforms, and points to a large number of these isoforms being unannotated. Overall, these results show that most TAHI isoforms match a splice junction chain in GENCODEv49. However, many of these SJC-matching FSM isoforms show ends that don’t match GENCODEv49. This suggests that the TAHI dataset can refine these isoforms by providing evidence-based tissue-specific TSS and polyA sites. We also found that for all tissues but testis, NIC isoforms strongly outnumbered NNC isoforms, which suggests that GENCODEv49 is largely complete at the level of splice sites.

### TAHI contains isoforms for most of the genes expressed in each tissue

After characterizing the TAHI isoform sets, we evaluated how comprehensively these sets covered expressed genes in each tissue. We therefore investigated whether an isoform set for a specific tissue contains at least one isoform for each gene expressed in that tissue. First, we determined which genes were expressed at what level in each tissue using a GTEx datasheet that summarizes gene expression in each tissue across many donors. Second, we took advantage that IG-28 assigns each of the isoforms it identifies to an annotated gene (should it overlap with a gene). Finally, we combined these data to determine what percentage of genes in a tissue had an isoform associated with it and how that percentage depended on the expression of those genes.

Across all tissues except testis, our dataset identified isoforms for ∼86% of genes expressed at ≥5 TPM, ∼75% of genes at ≥1 TPM, and ∼40% of genes at >0 TPM (Fig. 4C). Interestingly, testis had more genes expressed at each TPM threshold than any other tissue and TAHI isoform set for testis contained isoforms matching a lower fraction of those genes as it did in the other tissues. This indicated that a higher read depth would be required to capture the testis transcriptome as comprehensively as that of the other tissues in TAHI. Overall, these results showed that TAHI isoform sets contain isoforms for most lowly expressed genes (1-5 TPM) and the vast majority of medium- to highly expressed genes (>=5 TPM), making it a valuable resource for tissue-specific isoform composition.

### TAHI isoforms largely contain ENCODE isoforms

To compare TAHI isoform sets with previous efforts to establish tissue-level transcriptome references, we compared them with datasets generated by ENCODE^10^. Because different tools for isoform identification generate very different isoform sets even when analyzing identical data, we reanalyzed all ENCODE data with IG-28. To minimize the effect of small difference in TSS and polyA site positions, we compared the resulting ENCODE splice-junction chain (SJC) sets to TAHI SJC sets of the matching tissue. We found that for Adrenal, Brain, Colon, Kidney, and Skeletal Muscle, the TAHI SJC set mostly contained the ENCODE set, while containing many SJCs not found in the ENCODE sets (Fig. 5). This indicated that the TAHI SJC sets were more comprehensive than the ENCODE sets. For Lung and to a greater extent Heart, the ENCODE sets based on the most reads, TAHI and ENCODE SJC sets shared many SJCs but also both featured SJCs unique to the respective datasets – likely highlighting the different sequencing approaches used to generate the datasets.

**Fig. 5:**
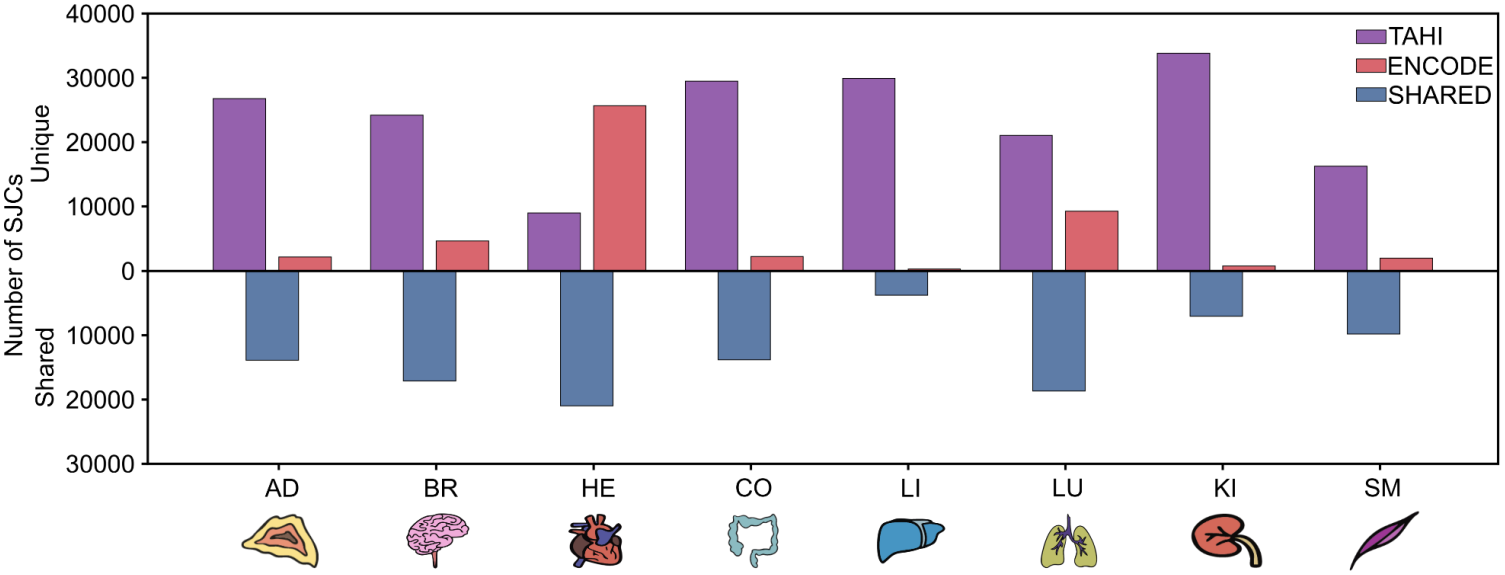
TAHI and ENCODE dataset comparison. For the tissues present in both TAHI and ENCODE, IG-28 isoforms and their splice-junction chains (SJCs) were compared. SJCs shared (blue) as well as unique to TAHI (purple) or ENCODE (red) are shown as bar plots.

### TAHI identifies genes with differential isoform expression across tissues

With TAHI representing the most comprehensive and evenly sequenced human tissue-level transcriptomes, we wanted to investigate what genes in the human genome show differential isoform expression between tissues. This investigation was enabled by the fact that, in addition to tissue-level isoform sets, IG-28 also generated a Combined isoform set for all tissues in the TAHI dataset. These isoforms were then quantified at the tissue level. This resulted in one shared set of isoforms with separate quantification for each tissue.

In total, this combined isoform set contained 250,580 spliced isoforms. 38,770 of these spliced isoforms were expressed by a single tissue (Fig. 6A left). Further, 16,326 of these single tissue isoforms were expressed by testis highlighting its unique transcriptome composition. In fact, 13% of all splice isoforms expressed by testis were expressed only in testis – a much higher percentage than all other tissues (1.2% average) (Fig. 6 center).

**Fig. 6:**
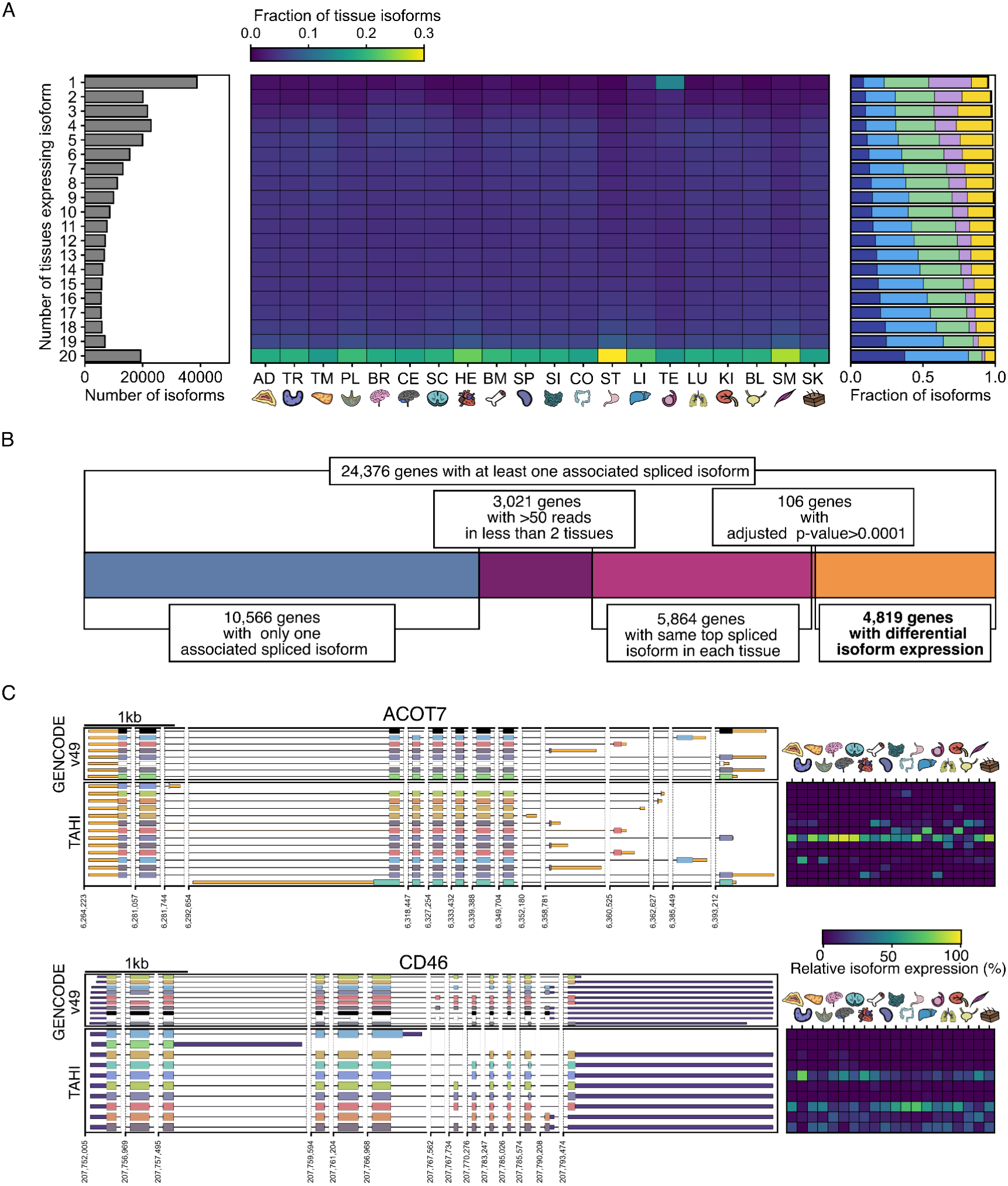
Differential isoform expression between tissues. A) Isoforms called on the entire TAHI dataset (Combined set) were binned based on the number of tissues that expressed them. The left panel shows the number of isoforms in each bin. Heatmap in the central panel shows the percentage of isoforms in each tissue that fall within each bin. Right panel shows horizontal stacked bars displaying the structural categories of the isoforms in each bin as determined by SQANTI3. B) Stacked bar plot indicating the number of genes associated with spliced isoforms from the Combined isoform set. Labels then indicate genes that were filtered for various reasons in the differential expression analysis as well as the number of resulting genes with differentially expressed isoforms. C) Two examples of genes with differential isoform expression are shown (ACOT7 and CD46). Genome Browser-like representation on the left shows the GENCODE ‘basic’ annotation on top (subsampled to a maximum of 10 isoforms) and spliced TAHI isoforms associated with the gene below. Navy/Orange UTRs indicate a +/- strand isoforms respectively. Identical CDSs are shown identical colors. On the right, heatmaps show the relative expression of each isoform normalized within each tissue.

Interestingly, only 32% of these single tissue isoforms fell into FSM and RM structural categories (Fig. 6A right). This percentage increased continuously the more tissues expressed an isoform. Of the 19,303 of spliced isoforms expressed by all 20 tissues, 80% fell into FSM and RM structural categories. This indicates that the more ubiquitous the expression of an isoform is across human tissues, the more likely its splice junction chain is to be present in the GENCODEv49 annotation.

Next, we aimed to identify genes that expressed multiple splice isoforms which show signs of meaningful differential isoform expression. First, we identified all expressed genes in our dataset. We found that 24,376 genes expressed at least one isoform (Fig. 6B). We then proceeded with filtering genes: 10,566 genes were filtered because they just expressed a single isoform which precluded differential isoform expression analysis. Another 3,021 of the remaining genes were filtered because all their isoforms combined did not match a minimum expression cut-off of >50 fl-cDNA reads for at least two tissues making statistical analysis too noisy. Next we filtered 5,864 genes because the same isoform was expressed the highest across all tissues (which matched the minimum expression cut-off). Separately for each remaining gene, we then applied a χ^2^-test on the isoform-by-tissue tables of the remaining genes and used Benjamini-Hochberg correction to adjust the resulting p-values. A p-value cut-off of p≤0.0001 filtered another 106 genes leaving 4,819 genes (Table S3) which showed evidence of differential isoform expression.

Examples of these genes include ACOT7 which showed the usage of several different transcription start sites (TSSs) in different tissues. On the other hand, CD46 showed several combinations of alternatively spliced internal exons between tissues (Fig. 6C).

Together, this analysis highlights how differential isoform usage between tissues diversifies the human transcriptome.

## DISCUSSION

Here, we introduce and characterize the isoform-level transcriptome annotations for human tissues that comprise TAHI. For each tissue, these TAHI annotations feature the coordinates and expression-levels of high-confidence evidence-based full-length transcript isoforms. TAHI annotations are intended to complement efforts like GENCODE, ENCODE, RefSeq, and GTEx by comprehensively profiling how different tissues express different isoforms at different levels.

The work on TAHI built on our experience with TAMI^22^, an effort to generate isoform-level annotations for mouse tissues. While we exclusively used the ONT-based R2C2 method for TAMI, we combined two fl-cDNA sequencing approaches for TAHI. To leverage their respective strengths, we used both PacBio Kinnex (read depth) and ONT-based R2C2 (read length) sequencing approaches, resulting in ∼450 million accurate fl-cDNA reads in total – ∼20 million fl-cDNA reads for each of 20 human tissues analyzed. To integrate and process the TAHI dataset, we used the newly released IG-28 tool,^15^ which identified and quantified high-confidence isoform sets for each tissue.

The design and implementation of TAHI results in several limitations of the resulting dataset. First, TAHI is limited to 20 tissues leaving many other tissues without deeply characterized transcriptome annotations. Second, each tissue-level transcriptome annotation is based on a single tissue sample, which means that it will be affected by the genetic variation within that one single tissue sample while not capturing the genetic variation across the human population. Third, the tissue-level transcriptome annotations in TAHI are based on bulk fl-cDNA and therefore lack information on how the cell-types within that tissue contribute to those transcriptomes. Single-cell fl-cDNA sequencing efforts – like those by the Tabula Sapiens consortium^23^ – might provide this cell-type-level information. However, they face technical limitations of single-cell processing, namely short and noisy fl-cDNA. Finally, while we aimed to capture long isoforms by using R2C2 to sequence size-selected fl-cDNA, this strategy is inherently limited by the preceding reverse transcription and PCR amplification of fl-cDNA. TAHI is therefore limited in its ability to capture isoforms longer than 8kb. This length limitation represents a major opportunity for future methods development in fl-cDNA sequencing.

Despite these limitations, TAHI provides resources to both 1) molecular biologists by aiding in the design of experiments that require knowledge of isoform composition of a gene of interest. Designing sgRNA for CRISPRa/i, siRNA for knock-downs, or primers for PCR and RT-qPCR or selecting transcript isoforms for overexpression will all benefit from tissue-specific isoform annotations. And 2) computational biologists by serving as a tissue specific reference for the alignment or pseudo-alignment of short-read RNA-seq reads. The exact annotation of tissue-specific TSS and polyA sites would likely be especially beneficial for single-cell methods limited to sequencing transcript ends.

To make access to TAHI raw data and tissue-specific isoform sets as easy as possible, they are freely available at SRA and through links in the UCSC Genome Browser^24^. The UCSC Genome Browser also contains TAHI tracks for each analyzed tissue, thereby providing easy-to-access information on the isoform compositions of individual genes. Finally, TAHI represents a cost-effective combination of technologies to generate high-quality full-length cDNA reads required for the accurate and quantitative isoform annotation in model and non-model organisms.

## METHODS

### fl-cDNA generation

Human RNA was purchased from Zyagen and Biochain. Five replicates of 200ng total RNA were processed into fl-cDNA using a modified Smart-seq2 protocol. To ensure quality, we ran 2 tissues at a time.

Full-length cDNA (fl-cDNA) was generated using a template-switching protocol. RNA was primed using a mix of oligo(dT) primers carrying a sample index and a universal priming sequence at their 5′ end, along with dNTPs and RNase inhibitor, and incubated at 50°C for 3 min. Reverse transcription was then performed with Maxima H Minus reverse transcriptase (Thermo Fisher) in 1× RT buffer with a template-switching oligonucleotide (TSO) containing a unique molecular identifier (UMI) and a second universal priming site, which was incorporated at the 3′ end of the first-strand cDNA (Table S4). Reactions were incubated at 50°C for 90 min, then enzymes were inactivated at 85°C for 5 min. Fl-cDNA was then PCR-amplified by adding a master mix of SeqAmp PCR buffer (1× final), ISPCR primers, and SeqAmp DNA polymerase (Takara Bio) to each replicate. Unique Nextera-indexed primers binding the universal priming sites were added separately to each replicate, allowing tissues to be multiplexed. Reactions were incubated at 37 °C for 30 min and 95 °C for 3 min, followed by 12 cycles of 98°C for 20s, 67°C for 15s and 72°C for 8 min, and a final extension at 72°C for 5 min. Replicates for each tissue were pooled, and equal masses of fl-cDNA from each tissue were combined for size fractionation.

The pooled cDNA was size-selected on the SageELF, which separates DNA into 12 size fractions. The pooled fl-cDNA was run twice using 0.75% agarose cassettes (1–18 kb range), each with 5 µg of input (the maximum capacity per run) and a different fractionation program targeting a slightly different size range, to ensure efficient capture of the full cDNA size range. We selected four size fractions (2–3 kb, 3–4 kb, 4–5 kb, and 5–7 kb) and processed them independently using the R2C2 method. Fractions below 2 kb were excluded, as shorter transcripts were already extensively captured by the Kinnex (PacBio) workflow.

### R2C2 Library Preparation

To circularize the fl-cDNA, each of the four size fractions was mixed with an equal mass of DNA splint in NEBuilder HiFi DNA Assembly Master Mix (NEB, E2621) and incubated at 50 °C for 1 hr 30 min. DNA splints were designed so that their ends were complementary to the ends of the cDNA. Non-circularized DNA was digested for 3 hours at 37°C using ExoI, ExoIII, and Lambda exonuclease (NEB) before heat inactivation for 20 min at 80°C. Circularized DNA was then cleaned using SPRI beads at a 0.8:1 (bead: sample) ratio.

Purified circularized cDNA was then used for rolling circle amplification (RCA) using Phi29 polymerase (NEB), dNTPs (10 mM), and exonuclease-resistant random hexamer primers (10 µM), and incubated for 18 hours at 30°C before heat inactivation for 10 min at 65°C. Next, the RCA product was debranched using T7 endonuclease I, incubated for 2 h at 37°C, then cleaned and concentrated using Monarch DNA Cleanup Columns.

Size-select for long cDNA molecules using diluted AMPure magnetic beads (3.2X ratio), then mix with the concentrated cDNA pool at a 3.2X molar ratio. Quantify the resulting R2C2 libraries using a Qubit fluorometer; a bright band above the 10 kb marker on the electropherogram indicates successful amplification and circularization.

ONT libraries were prepared from R2C2 DNA using the ONT ligation kit (SQK-LSK114), and each size bin was sequenced independently on ONT PromethION flow cells (R10.4). Flow cells were flushed with DNase I and loaded with additional libraries repeatedly to increase sequencing throughput.

Raw read data for each size bin were basecalled with Dorado v1.0 (r10.4.1_e8.2_400bps_sup@v5.0.0 model), then processed with the C3POa tool (v3.2) to generate R2C2 consensus reads. R2C2 consensus reads for each size bin were then poly (A) trimmed with the RemovePolyA.py script of the IG-28 tool and merged based on their UMIs using the BC1 tool (v0.95)^16^. Afterward, UMI sequences themselves were removed from the merged, trimmed R2C2 consensus reads by discarding the first 34 nucleotides of each read.

### Kinnex-PacBio data processing and preparation

Emerid Genomic Services (Kannapolis, NC, USA) performed Kinnex library preparation and sequencing. Full-length cDNA for the Kinnex libraries was prepared with the Iso-Seq Express 2.0 Kit from the same 20 tissue RNA samples used for R2C2 (Table S1). The Kinnex full-length RNA kit (PacBio) was then used to concatenate the full-length cDNAs into long double-stranded arrays, which were converted into SMRTbell libraries and sequenced on 8 SMRT Cells on the Revio system. Libraries were sequenced with both the original Revio chemistry and the newer SPRQ chemistry (PacBio, 2024).

Emerid also performed data preprocessing: generating HiFi reads (ccs), deconcatenating those HiFi reads into fl-cDNA reads (skera), and adapter and polyA trimming those fl-cDNA reads (lima)

### Gene-level analysis

The TAHI dataset was processed using IG-28, which runs as a series of modules. To start, fl-cDNA read files were associated with their respective metadata in a sample sheet, then IG-28 Module A was run, which used minimap2^17^ to align reads to the GRCh38 primary assembly.

IG-28 Module G was run next which used featureCounts^18^ and the GENCODEv49 annotation. After featureCounts completes, Module G separates gene counts by tissue to generate a Tissue-by-Gene count matrix. For each tissue, gene counts were converted to reads per million (RPM) by dividing the number of reads associated with each gene by the number of reads associated with that tissue and multiplying by 1 million.

Spearman correlation coefficient (ρ) was calculated between TAHI tissue and GTEx (v11) gene expression data (median TPM per tissue).

### Isoform identification and quantification

IG-28 Module D was used to identify and quantify isoforms for each tissue individually and for all tissues combined. IG-28 was run with the following parameters to deal with the high depth and slightly less than optimal RNA quality: -i 2, -R5 -r 0.001.

Isoforms identified in each tissue were then characterized with SQANTI3 (v5.2.1)^20^ against the GENCODEv49 annotation, which assigns each isoform to a structural category based on how its splice junctions match the reference.

### Differential isoform analysis

The quantification count file for the combined isoform set was processed gene-by-gene. In this file, isoforms are already assigned to genes, so the first step was to generate an isoform-by-tissue matrix for each gene. Next, tissues (columns) were removed from the gene matrices if their sum across all isoforms was <= 50. Only gene matrices with at least 2 isoforms (rows) and at least 2 remaining tissues (columns) were further analyzed. If all the remaining tissues (columns) in a gene matrix shared the same highest isoform, the matrix was not further analyzed. The remaining matrices were tested using the *scipy*.*stats chi2_contingency* function, which performs a χ^2^ contingency test to produce a p-value. All p-values were collected, and multiple-testing adjusted using the *scipy*.*stats false_discovery_control*, which performs a Benjamini-Hochberg correction.

## DATA AVAILABILITY

Human tissue fl-cDNA data generated by the ONT-based R2C2 and the PacBio Kinnex method is available at SRA under Bioproject - PRJNA1446092.

TAHI isoform tracks are available on the UCSC Genome Browser at : https://public.gi.ucsc.edu/vollmerslab/TAHI/TAHI.html

## CODE AVAILABILITY

IG-28 is available on GitHub at https://github.com/christopher-vollmers/IG28

## Supplemental Data to

**Table S1:**
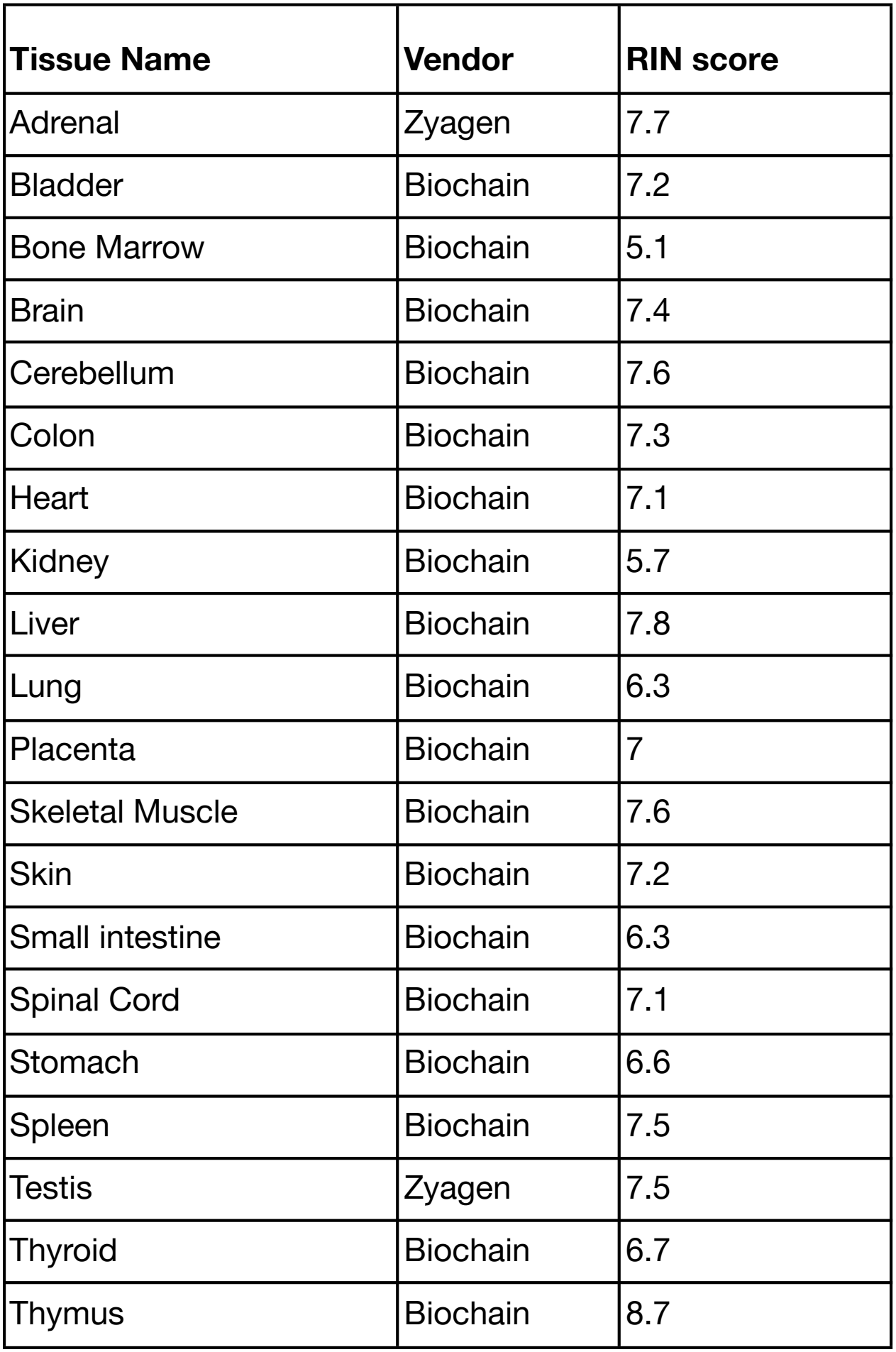
Commercial suppliers and RIN scores for human tissue RNA samples

| **Tissue Name** | **Vendor** | **RIN score** |
|---|---|---|
| Adrenal | Zyagen | 7.7 |
| Bladder | Biochain | 7.2 |
| Bone Marrow | Biochain | 5.1 |
| Brain | Biochain | 7.4 |
| Cerebellum | Biochain | 7.6 |
| Colon | Biochain | 7.3 |
| Heart | Biochain | 7.1 |
| Kidney | Biochain | 5.7 |
| Liver | Biochain | 7.8 |
| Lung | Biochain | 6.3 |
| Placenta | Biochain | 7 |
| Skeletal Muscle | Biochain | 7.6 |
| Skin | Biochain | 7.2 |
| Small intestine | Biochain | 6.3 |
| Spinal Cord | Biochain | 7.1 |
| Stomach | Biochain | 6.6 |
| Spleen | Biochain | 7.5 |
| Testis | Zyagen | 7.5 |
| Thyroid | Biochain | 6.7 |
| Thymus | Biochain | 8.7 |

**Table S2:**
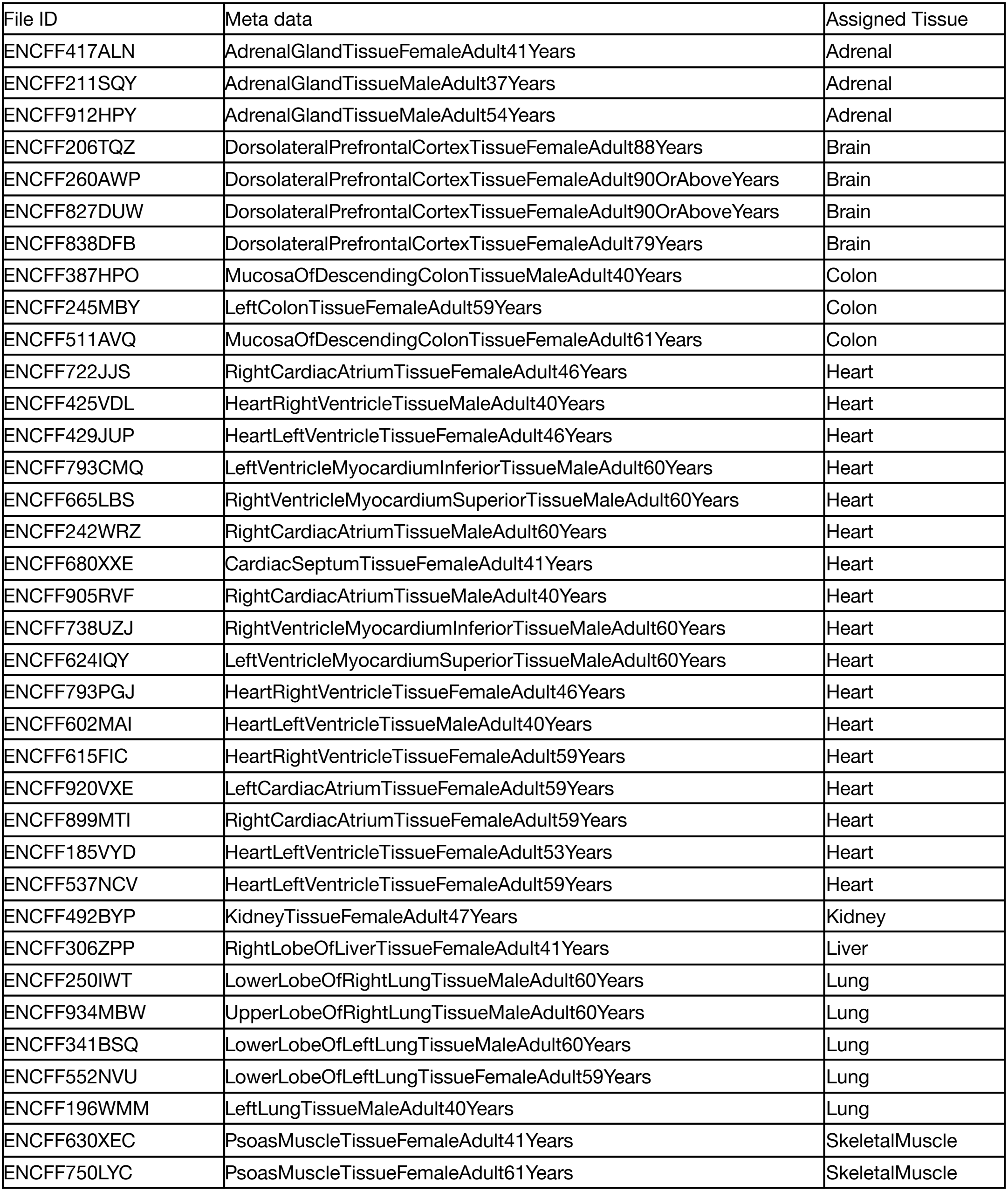
ENCODE data and associated meta data.

**Table S4:**
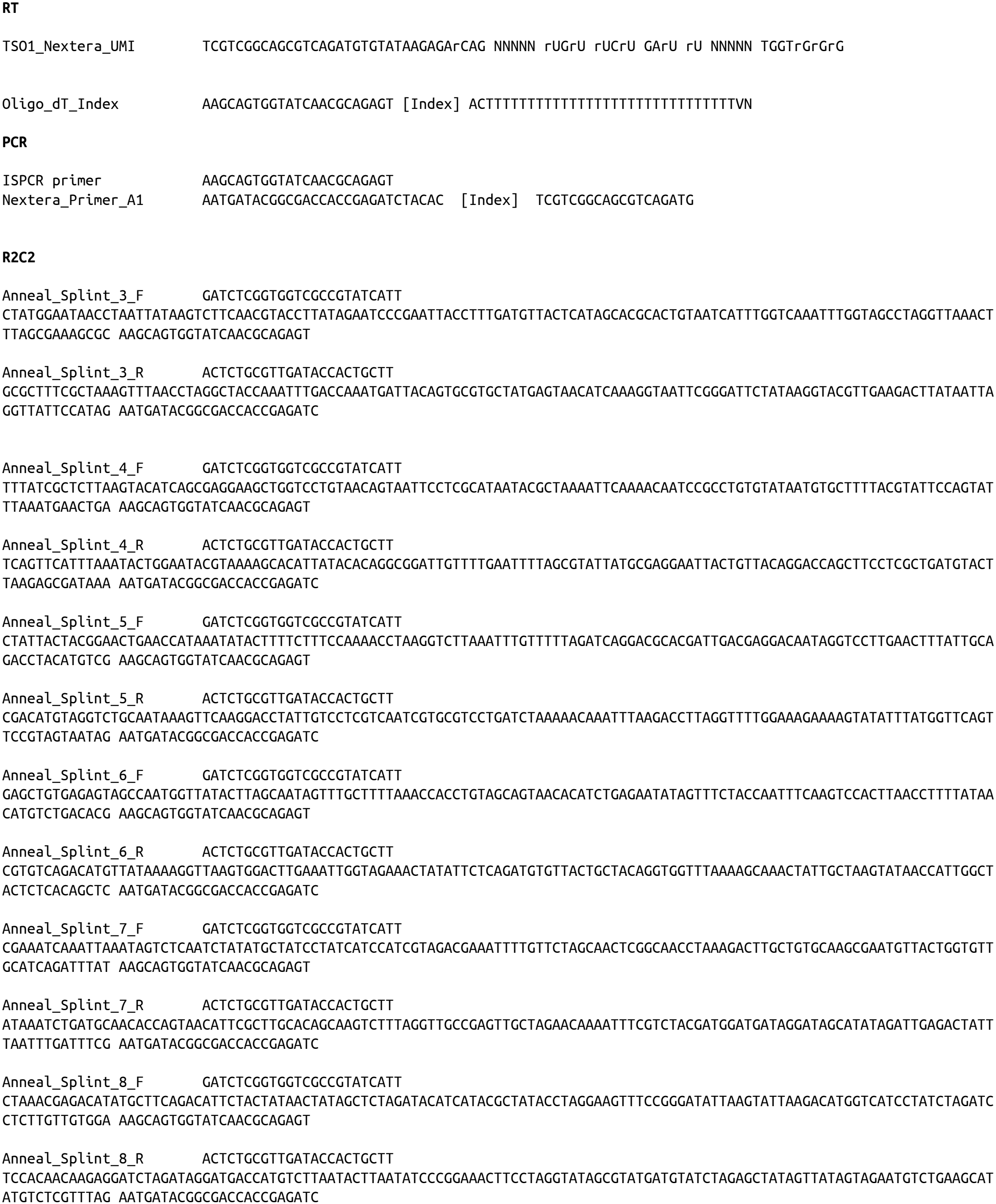
Oligos used in this study.

**Fig. S1:**
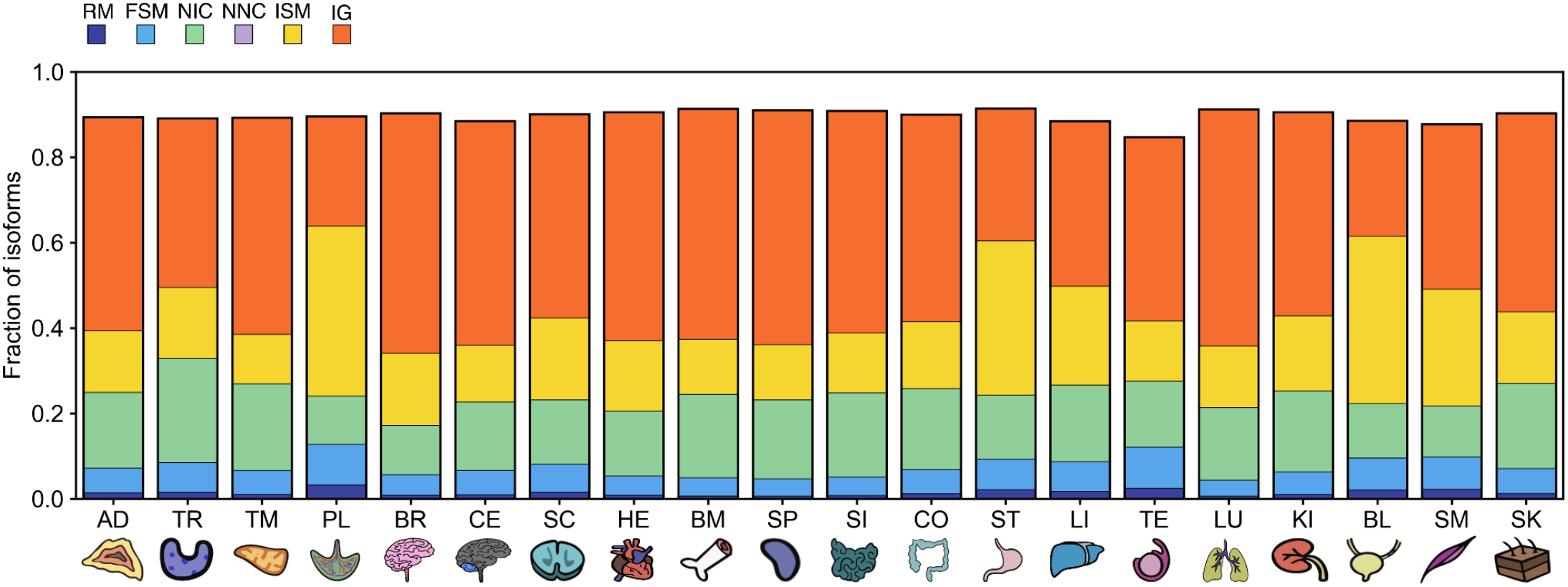
Structural categories of single exon isoforms. For each tissue, the structural categories of single exon TAHI isoforms as determined by SQANTI3 are shown as stacked bars.

